# First Molecular and Cytological Evidence of Philaster-Associated Scuticociliatosis and Microbiome shifts in the Invasive Sea Urchin *Diadema setosum* from the Eastern *Mediterranean* Sea

**DOI:** 10.64898/2026.12.16.774580

**Authors:** Rephael Yavetz, Shira Finkelstein, Michael Kantorowitz, Dan Tchernov, Matan Oren, Dalit Meron

## Abstract

Recurrent mass mortality events (MMEs) of diadematoid sea urchins have caused widespread ecological disruption across tropical and subtropical benthic marine ecosystems. The invasive long-spined sea urchin *Diadema setosum* has rapidly expanded across the eastern Mediterranean Sea since 2006, where widespread die-offs have been reported. In the Caribbean Sea, the Red Sea, and the western Indian Ocean, mass mortalities of *Diadema* species have been linked to a pathogenic scuticociliate of the genus *Philaster*. However, the etiology of Mediterranean mortality events remains uncertain, with previous investigations attributing mortality to opportunistic *Vibrio* bacteria without detecting eukaryotic parasites.

Here, we report the first molecular and cytological evidence of a previously reported disease-associated *Philaster* lineage in symptomatic *D. setosum* individuals, sampled in June 2026 at a flow-through seawater facility in Michmoret, on the Mediterranean coast of Israel. Symptomatic individuals exhibited acute spine loss and epidermal lesions, and actively swimming, pyriform scuticociliates were observed in the coelomic fluid. Lineage-specific 18S rRNA gene PCR was performed on coelomic fluid, peristomial tissue, and lesion samples from five symptomatic individuals. All five tested positive in at least one anatomical site. Among asymptomatic individuals, only one weak amplification was detected, in the external peristomial tissue of one individual. Sanger sequencing of positive amplicons confirmed 100% identity with previously reported *Philaster apodigitiformis* sequences from diseased *D. setosum* in the Red Sea and southern Aegean Sea.

To characterize the disease-associated microbiome, 16S and 18S rRNA metabarcoding was performed across anatomical compartments. 18S rRNA gene sequencing detected Philasterida-related sequences in all symptomatic individuals and across all anatomical compartments examined. Bacterial community composition in the peristomial tissue differed significantly between symptomatic and asymptomatic individuals. Symptomatic peristomial samples showed pronounced enrichment of Nitrincolaceae (mean relative abundance 38.2% versus 0.24% in asymptomatic individuals) and higher relative representation of *Vibrio. Vibrio* was also detected in affected tissue and coelomic fluid.

These findings provide the first molecular and cytological support for *Philaster*-associated scuticociliatosis in Mediterranean *D. setosum* and highlight the need for further investigation of its distribution and potential ecological implications for native sea urchin populations.

## 1. Introduction

Biological invasions and emerging infectious diseases are major drivers of change in marine biodiversity, and their effects may interact with broader environmental changes, including climate change (Pfenning-Butterworth et al., 2024; Feis et al., 2016). Sea urchins (Echinoidea) are important herbivores in coastal marine ecosystems, where they regulate macroalgal growth and contribute to the structure of benthic communities (Bronstein & Loya, 2014; Schmidt et al., 2026). Among tropical and subtropical echinoids, long-spined sea urchins of the family Diadematidae play a particularly important ecological role through grazing (Muthiga & McClanahan, 2020). Consequently, mass mortality events (MMEs) affecting these sea urchins can have major ecological consequences, potentially shifting benthic communities from habitats with high species richness to degraded, algal-dominated states (Hughes et al., 1985; Levitan et al., 2023).

The long-spined sea urchin *Diadema setosum* (Leske, 1778), an Indo-Pacific species, entered the Mediterranean Sea via the Suez Canal and was first recorded there in 2006 (Galil, 2006). It subsequently established populations across the eastern Mediterranean, including the Levantine Basin and the southern Aegean Sea (Bronstein, 2018). As a non-indigenous herbivore, its establishment may influence local ecological interactions, including competition with native sea urchins and grazing pressure on benthic communities (Zirler et al., 2023). Since 2022, widespread mortality events affecting *D. setosum* have been reported across the eastern Mediterranean, including Greece and Turkey (Zirler et al., 2023; Skouradakis et al., 2024; Dinçtürk et al., 2024). These events raised concerns about the occurrence and potential spread of infectious agents in the region.

Invasive species may encounter local pathogens, potentially acting as additional hosts or reservoirs, while pathogens may also be introduced together with their non-native hosts and subsequently spread to native species (Goedknegt et al., 2016). Such processes can influence disease dynamics and have consequences for native populations and recipient communities. For an invasive herbivore such as *D. setosum*, disease-related mortality may affect not only its population dynamics and further spread, but also grazing pressure and the structure of recipient benthic communities (Zirler et al., 2023). Determining whether Mediterranean *D. setosum* mortality is associated with the *Philaster* lineage is therefore relevant both to understanding disease emergence and to assessing its potential ecological implications.

In early 2022, a major MME affected populations of *Diadema antillarum* throughout the Caribbean Sea, with severe population declines reported across the region (Hylkema et al., 2023). Molecular and histological investigations identified a scuticociliate most similar to *Philaster apodigitiformis* as the primary causative agent of Diadema scuticociliatosis (DSc) (Hewson et al., 2023). Similar mass mortality events subsequently affected *D. setosum* and *Echinothrix calamaris* across the Red Sea, the Gulf of Oman, and the western Indian Ocean. Molecular analyses detected the same *Philaster* 18S rRNA gene lineage in these affected populations across geographically distant marine systems (Roth et al., 2024; Quod et al., 2024). These reports raised the possibility that Mediterranean mortality events might be associated with this pathogen.

However, the etiology of Mediterranean Sea urchin mortalities remained unresolved. Early field observations suggested that an infectious agent might be involved (Zirler et al., 2023), whereas a subsequent investigation of moribund *D. setosum* from the Aegean coast of Turkey identified pathogenic *Vibrio* spp. but reported no ciliate or other eukaryotic parasites in coelomic fluids (Dinçtürk et al., 2024). More recently, an investigation of a mass mortality event in Gökova Bay, Türkiye, detected *Vibrio alginolyticus* and *V. diabolicus* in diseased urchins and identified *Philaster apodigitiformis* sequences exclusively in diseased individuals (Demircan et al., 2025). Together, these findings suggest that both bacterial and ciliate agents may be associated with Mediterranean *D. setosum* mortalities, although the respective roles of these agents and their potential interactions remain unclear.

Previous studies have characterized bacterial communities associated with sea urchins in different anatomical compartments, including the coelomic fluid, gut, and external surfaces such as spines (Faddetta et al., 2020; Tanrattanapitak & Pairohakul, 2018; Rodríguez-Barreras et al., 2023). More recently, Vilanova-Cuevas et al. (2025) investigated bacterial microbiome differences between scuticociliatosis-affected and apparently unaffected *D. antillarum* in the Caribbean, and reported changes in bacterial community composition associated with the disease. However, the relationship between *Philaster*-associated disease and the bacterial and micro-eukaryotic communities associated with Mediterranean *D. setosum* has not yet been investigated across different anatomical compartments.

In this study, we examined symptomatic and asymptomatic *D. setosum* individuals collected along the Mediterranean coast of Israel in June 2026. We combined pathological observations and cytological examination with targeted PCR amplification and Sanger sequencing to investigate the presence of a *Philaster*-related scuticociliate previously implicated in mass mortality events of diadematid sea urchins. In parallel, we employed high-throughput 16S and 18S rRNA gene amplicon sequencing to characterize bacterial and micro eukaryotic communities across distinct anatomical compartments and identify disease-associated shifts in microbial community composition. Our findings provide the first molecular and cytological evidence of *P. apodigitiformis* associated scuticociliatosis in *D. setosum* from the Mediterranean Sea, while offering initial insights into microbiome alterations associated with disease.

## 2. Materials and Methods

### 2.1 Specimen Maintenance and Sampling

In June 2026, eight *Diadema setosum* individuals were collected from the EMS coastal waters (Michmoret, Israel, 32.4066°N, 34.8672°E) and maintained in open flow-through sea tables at coastal laboratory facilities adjacent to the Mediterranean Sea. Collection was conducted under a permit issued by the Israel Nature and Parks Authority (Permit No. 2025/43931).

Five individuals developed acute spine shedding and epidermal lesions and were housed in separate tanks. The remaining three asymptomatic individuals exhibited intact spines and lesion-free tissue. Similar disease signs were also observed in wild *D. setosum* in the surrounding area during this period (unpublished field observations). Following the appearance of these signs, symptomatic and asymptomatic individuals were examined and sampled. Seawater in these systems was pumped continuously from the ambient eastern Mediterranean Sea and subjected to coarse filtration via a sand filter (seawater temperature: 26 ± 0.5 °C; salinity: 39.8 PSU).

### 2.2 Gross Pathological Assessment and Cytological Examination

External disease signs, including spine loss, epidermal lesions, spine motility, and tube-foot attachment, were visually assessed at the time of sampling. Coelomic fluid was aseptically aspirated from the coelomic cavity using a sterile 25G needle inserted through the peristomial tissue. Fresh coelomic fluid was immediately evaluated under light and stereomicroscopy (Zeiz Primostar 3 magnification 400-1000) to assess the presence and locomotion of live scuticociliates.

### 2.3 Tissue Sampling and DNA Extraction

For molecular analyses and amplicon sequencing, sterile swabs were used to collect samples from the peristomial tissue of each specimen. In symptomatic individuals, additional swabs were taken from denuded epidermal lesions. Coelomic fluid samples, collected as described above, were also used for DNA extraction. Total DNA was extracted from swabs and coelomic fluid using the DNeasy PowerSoil Pro Kit (QIAGEN, Cat. No. 47016), according to the manufacturer’s protocol.

### 2.4 Lineage-Specific Diagnostic PCR and Sanger Sequencing (Pathogen Identification)

Diagnostic PCR targeting the Ciliophora 18S rRNA gene to identify the pathogenic Philaster lineage was performed using degenerate primers 384F (5′-YTB GAT GGT AGT GTA TTG GA-3′) and 1147R (5′-GAC GGT ATC TRA TCG TCT TT-3’) 18S rRNA (Dopheide et al., 2008). PCR amplifications were conducted with the following cycling parameters: initial denaturation at 95°C for 3 min; followed by 35 cycles of denaturation at 95°C for 30 s, annealing at 53°C for 30 s, and elongation at 72°C for 45 s; with a final extension at 72°C for 5 min, yielding an expected amplicon of ∼750 bp. Amplicons were resolved by 1.5% agarose gel electrophoresis alongside negative extraction controls and positive controls. Positive amplicons were purified and subjected to bidirectional Sanger sequencing (Hylabs, Jerusalem, Israel). Raw reads were trimmed and merged according to the samples and compared to the NCBI GenBank using BLASTn.

### 2.5 16S and 18S rRNA metabarcoding of the Diadema tissue-associated community

To characterize co-occurring bacterial communities and micro-eukaryotic profiles across anatomical compartments, dual-amplicon next-generation sequencing (NGS) was performed using a two-stage PCR protocol with Fluidigm Common Sequence (CS) tags. The V4 region of the bacterial 16S rRNA gene was amplified using primers CS1_518F (5′-ACACTGACGACATGGTTCTACACCAGCAGCCGCGGTAATACG-3′) and CS2_806Rb (5′-TACGGTAGCAGAGACTTGGTCTGGACTACNVGGGTWTCTAAT-3′) targeting microbial small subunit rRNA genes (Caporaso et al., 2011). In parallel, micro-eukaryotic communities were profiled by amplifying a ∼200-bp fragment of the 18S rRNA gene using CS-tagged universal eukaryotic primers CS1_Euk1391F (5′-ACACTGACGACATGGTTCTACAGTACACACCGCCCGTC-3′) and CS2_EukBr-R (5′-TACGGTAGCAGAGACTTGGTCTTGATCCTTCTGCAGGTTCACCTAC-3′) (Stoeck et al., 2010). Primary PCR amplifications were conducted with the following cycling parameters: initial denaturation at 98°C for 3 min; followed by 10 cycles of denaturation at 98°C for 30 s, annealing at 50°C for 30 s, and elongation at 72°C for 1 min; followed by 15 cycles of denaturation at 98°C for 30 s, annealing at 60°C for 30 s, and elongation at 72°C for 1 min; with a final extension at 72°C for 5 min. In a subsequent secondary amplification, sample-specific 10-base barcodes from the Access Array Barcode Library for Illumina (Fluidigm) were incorporated. Pooled amplicon libraries were purified and sequenced with a 15% PhiX spike-in on an Illumina MiniSeq flow cell at the Genome Research Core (GRC, University of Illinois at Chicago). Demultiplexed FASTQ files were quality-evaluated using FastQC and processed in QIIME2 using the DADA2 pipeline to infer amplicon sequence variants (ASVs).

To examine the taxonomic identity of the dominant 18S rRNA gene ASVs, the 16 most abundant variants, collectively accounting for approximately 97% of all reads, were individually examined using BLAST against the NCBI nucleotide (nt) database. The results were used to distinguish host-derived sequences from those affiliated with Ciliophora. Only the six ASVs with reliable and relevant taxonomic assignments are presented in Supplementary Table S1.

### 2.6 Bioinformatic Processing and Statistical Analysis

Raw sequencing reads were quality-checked using FastQC (v0.11.9) and processed in QIIME 2 (v2023.2). Amplicon sequence variants (ASVs) were inferred using DADA2 including quality filtering, denoising, and chimera removal. Reads were trimmed to 250 bp. Non-bacterial sequences, including chloroplast and mitochondrial sequences, were removed. Bacterial ASVs were taxonomically classified using the SILVA 138.1 SSU reference database and the QIIME 2 feature-classifier.

Statistical analyses were performed in R (v4.5.2). ASV tables, taxonomic assignments, For the bacterial diversity analyses, we retained ASVs with at least 10 reads in total across all biological samples. ASVs detected in both biological samples and the PCR negative control were retained if they met this threshold. Alpha diversity was assessed using expected ASV richness, Shannon diversity, and the inverse Simpson index. Expected ASV richness was standardized to 4000 reads, whereas Shannon and inverse Simpson indices were calculated from unrarefied counts. Differences between symptomatic and asymptomatic individuals were assessed using exact Wilcoxon rank-sum tests, with effect sizes estimated using Cliff’s delta and p-values adjusted for multiple comparisons using the Benjamini–Hochberg procedure in the R stats package.

Beta diversity was assessed using Bray–Curtis dissimilarities calculated from relative abundances and visualized using principal coordinates analysis (PCoA). Differences in community composition between symptomatic / asymptomatic groups were evaluated using PERMANOVA, considering all 35 possible group assignments for the four symptomatic and three asymptomatic samples. Homogeneity of multivariate dispersion was assessed using PERMDISP with 999 permutations (vegan v2.7-5). Candidate bacterial ASVs were compared against sequences in the NCBI SILVA database for taxonomic identification. Candidate bacterial ASVs were compared against the NCBI SILVA database for taxonomic identification.

## 3. Results

### 3.1 Pathological Manifestations and Live Microscopy Observations

All symptomatic *Diadema setosum* specimens exhibited progressive behavioral impairment and tissue degradation: including loss of tube-foot adhesion, inability to right themselves, rapid shedding of primary and secondary spines, and epidermal tissue loss (Figure 1). These changes left areas of the underlying test exposed, with a denuded and bleached appearance. Affected individuals died within 24–48 h after the first signs of disease. Microscopic examination of fresh coelomic fluid wet mounts revealed high densities of actively swimming, pyriform ciliated cells, morphologically identified as scuticociliates, in two of the three symptomatic specimens examined (Figure 2). In contrast, no ciliates were detected in the coelomic fluid in any of the three asymptomatic specimens, all of which maintained intact, responsive spines and lesion-free tissue (Table 1).

**Table 1.** Summary of disease, cytological, and molecular findings in symptomatic and asymptomatic *Diadema setosum* individuals.

| **Urchin ID** | **Visual Phenotype** | **Body region** | **Ciliate microscopy** | **Philaster-specific PCR (band)** | **18S NGS (Philaster) (NCBI)** | **16S NGS (band)** |
|---|---|---|---|---|---|---|
| U1 | Symptomatic | CF | + | - | + | + |
|  |  | PR |  | + | + | + |
|  |  | Lesion |  | + | + | + |
| U2 | Symptomatic | CF | + | + | + | + |
|  |  | PR |  | + | + | + |
|  |  | Lesion |  | + | + | + |
| U3 | Symptomatic | CF | - | - | + | + |
|  |  | PR |  | + | + | + |
|  |  | Lesion |  | + | + | + |
| U7 | Symptomatic | CF | ND | + | + | - |
|  |  | PR |  | - | + | + |
|  |  | Lesion |  | + | + | - |
| U8 | Symptomatic | CF | ND | + | ND | + |
|  |  | PR |  | ND | ND | ND |
|  |  | Lesion |  | ND | ND | ND |
| U4 | Asymptomatic | CF | - | - | - | - |
|  |  | PR |  | - | - | + |
| U5 | Asymptomatic | CF | - | - | - | - |
|  |  | PR |  | faint | - | + |
| U6 | Asymptomatic | CF | - | - | + | + |
|  |  | PR |  | - | - | + |

Visual phenotype: Symptomatic = spine loss and epidermal lesions; Asymptomatic = intact spines and normal spine motility.
CF = Coelomic fluid; PR = Peristomial region; Lesion = Epidermal lesion. Positive = detected; Negative = not detected; ND = not done; Faint = faint PCR band.

**Figure 1.**
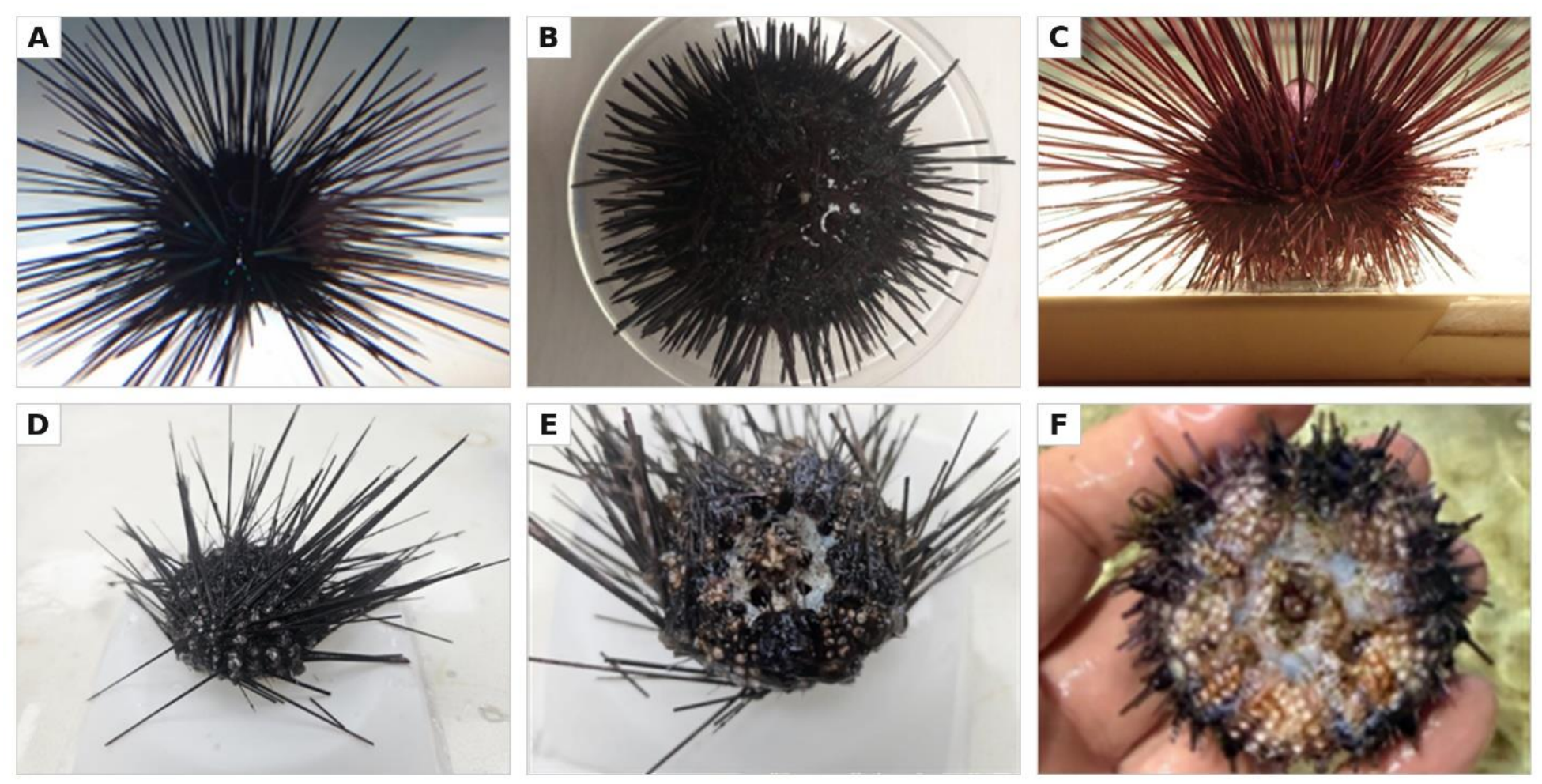
External disease signs of scuticociliatosis in Mediterranean *Diadema setosum*. **(A–C) Asymptotic individuals** exhibiting intact, dense spines and normal epidermal pigmentation. **(D–F) Symptomatic individuals** showing progressive signs of scuticociliatosis: **(D)** lateral/aboral view with marked spine loss and exposed tubercles; **(E, F)** oral views clearly revealing massive spine sloughing around the mouth, necrosis and tissue degradation of the peristomial tissue, and extensive exposure of the white calcified test plates and Aristotle’s lantern.

**Figure 2.**
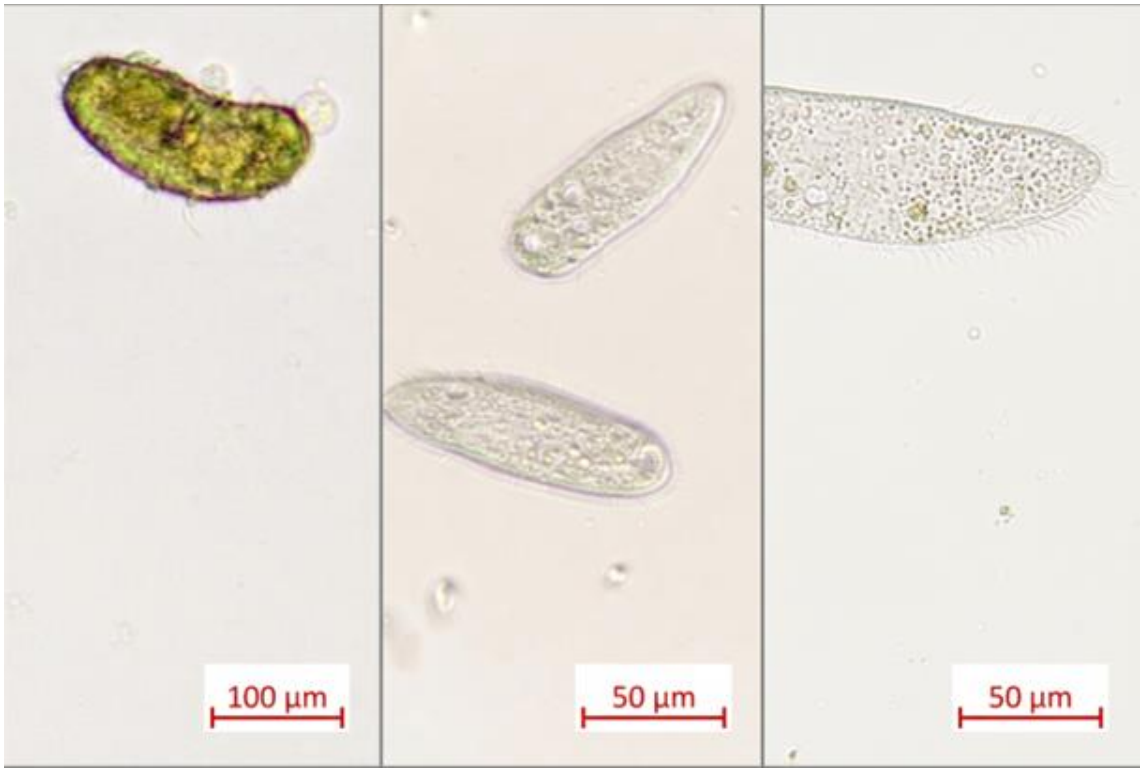
Light micrographs of pyriform ciliated cells observed in the coelomic fluid of symptomatic *Diadema setosum*.

### 3.2 Molecular Detection and Sequence Identification of Scuticociliates

Diagnostic PCR targeting the Ciliophora 384F-1147R region of the 18S rRNA gene amplified the expected ∼750-bp product, almost exclusively in the tissues of the symptomatic individuals (Figure S1). All five visually symptomatic *D. setosum* individuals tested positive in at least one anatomical site. Overall, amplification was detected in 10 of the 13 anatomical sites sampled (77%), including lesion tissue, peristomial swabs, and coelomic fluid. In contrast, among visually asymptomatic specimens (n = 3), only 1 of the 6 sampled sites (16.7%) yielded an amplicon, specifically appearing as a single faint, low-intensity band restricted to the peristomial swab of one individual, while all other samples remained negative. (Table 1, Figure S1). Bidirectional Sanger sequencing of amplicons from representative specimens showed (100%) nucleotide identity with the equivalent shorter database sequence of the pathogenic *Philaster apodigitiformis* lineage recovered from diseased *D. setosum* in the Gulf of Aqaba (GenBank: OR588769–OR588777) (Roth et al., 2024) and Southern Aegean Sea (GenBank: PP990204) (Demircan et al. 2025).

### 3.3 Micro-Eukaryotic Community Profiles (18S rRNA)

High-throughput 18S rRNA amplicon sequencing was used to assess the presence of micro-eukaryotic taxa. Approximately 88% of sequencing reads were assigned to host-derived sequences. Philasterida-related sequences showed similarity to reference sequences, including GenBank accessions PX460323.1 and JQ956549, and accounted for approximately 5.2% of the total sequencing reads. Manual BLAST examination of the dominant ASVs indicated that approximately 52% of the non-host-derived reads among the examined sequences were affiliated with Ciliophora. Given the high proportion of host-derived reads, the analysis focused on the presence or absence of Philasterida-related sequences rather than their relative abundance. Their detection across symptomatic and asymptomatic individuals and the examined anatomical compartments is summarized in Table 1. The six ASVs with reliable and relevant taxonomic assignments are presented in Table S1.

### 3.4. Bacterial Community Composition

To ensure comparability between symptomatic (n = 4) and asymptomatic (n = 3) individuals, alpha-diversity, beta-diversity, and taxonomic composition analyses were restricted to the peristomial region, which was the only anatomical compartment yielding successful bacterial 16S rRNA gene amplification across all samples. Other anatomical compartments, in which amplification was successful only in a subset of samples, were examined separately for the presence of specific bacterial families

#### 3.4.1. Microbiome Alpha Diversity

Alpha diversity was compared between peristomial swabs from symptomatic and asymptomatic *D. setosum*. All three diversity metrics showed lower median values in symptomatic individuals, although none of the differences was statistically significant. Median expected ASV richness, standardized to 4,000 reads, was 89.07 in symptomatic individuals and 148.94 in asymptomatic (exact Wilcoxon rank-sum test, *p* = 0.629; Cliff’s δ = 0.33). Median Shannon diversity was 3.81 and 4.45, respectively (*p* = 0.229; Cliff’s δ = 0.67), while median inverse Simpson diversity was 30.82 in symptomatic individuals and 53.42 in asymptomatic (*p* = 0.229; Cliff’s δ = 0.67). Following Benjamini–Hochberg adjustment, all adjusted *p*-values were ≥ 0.343. (Figure 3).

**Figure 3.**
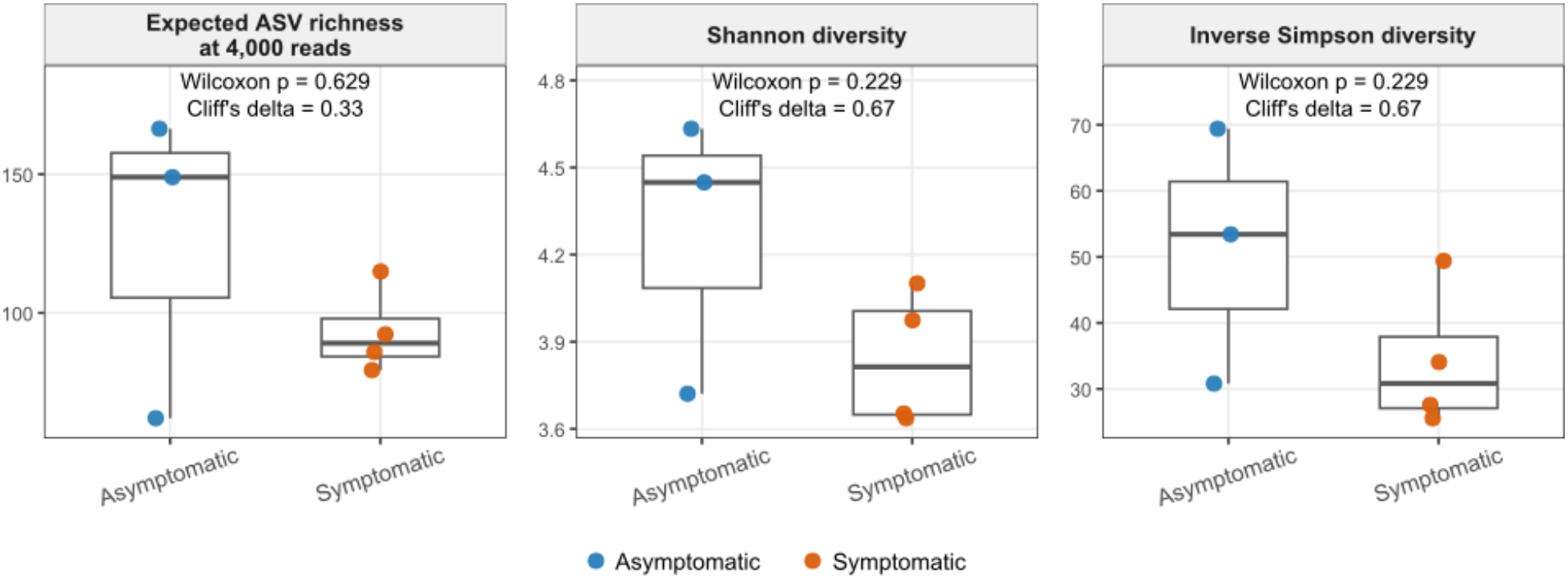
Relative bacterial abundance on peristomial swabs of asymptomatic and symptomatic sea urchins. Boxplots representing bacterial alpha diversity across peristomial swabs of asymptomatic (blue) and symptomatic (red) *Diadema setosum* sea urchins, evaluated using three complementary metrics: Expected ASV Richness, Shannon Diversity Index, and Inverse Simpson Diversity Index. The central horizontal line indicates the median.

#### 3.4.2. Microbiome Beta Diversity

Bray–Curtis dissimilarities in bacterial community composition between symptomatic and asymptomatic individuals were visualized using principal coordinates analysis (PCoA). The first and second axes explained 44.3% and 21% of the variation, respectively (Figure 4). Exact one-factor PERMANOVA, evaluating all 35 possible assignments of four symptomatic and three asymptomatic samples, detected a significant difference between the groups (pseudo-*F* = 2.318, *R*^2^ = 0.422, exact *p* = 0.029). Group membership therefore accounted for 42.2% of the observed variation in Bray–Curtis community dissimilarities. PERMDISP did not detect a significant difference in multivariate dispersion between the groups (*p* = 0.184).

**Figure 4.**
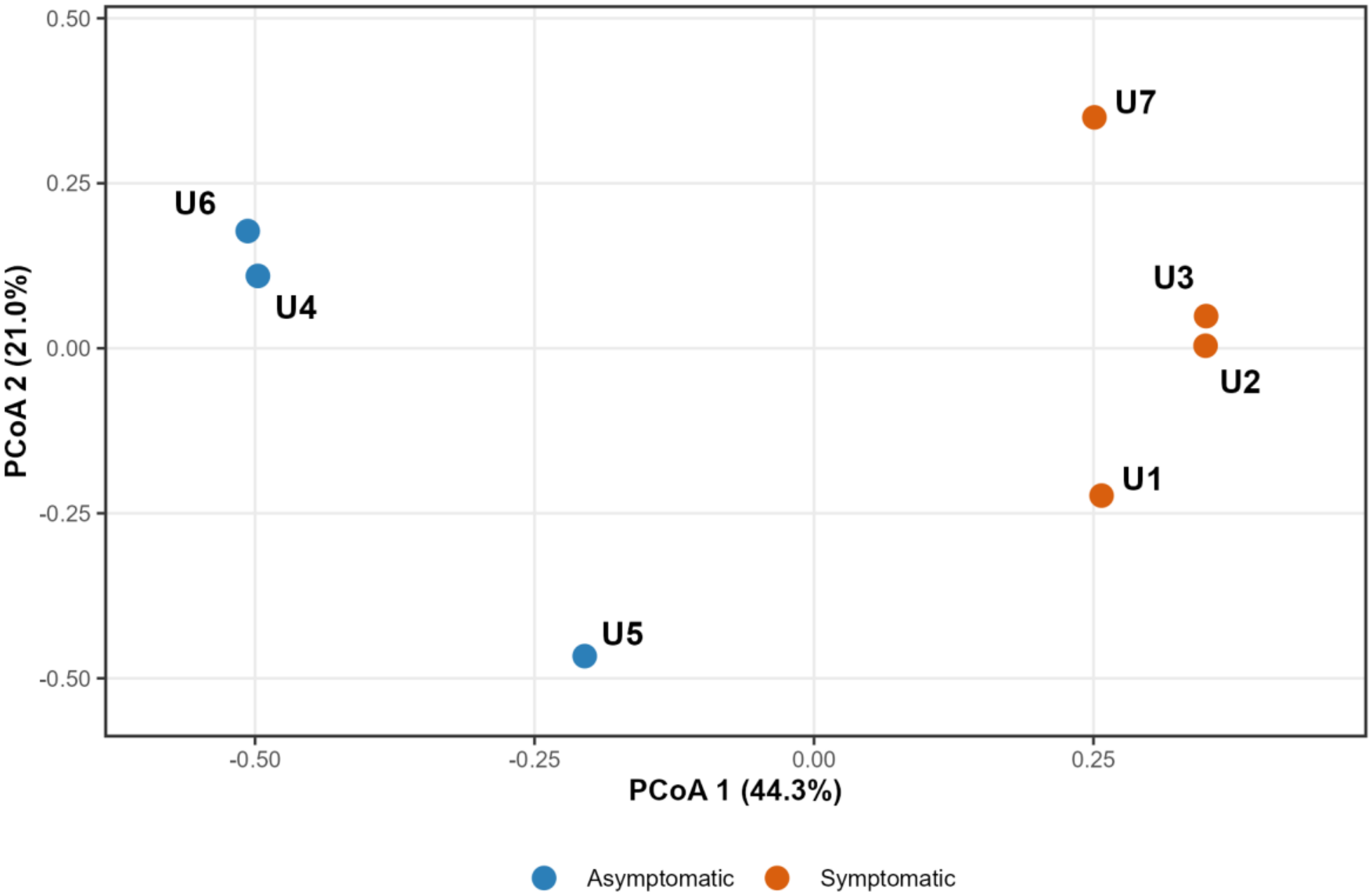
Principal Coordinate Analysis (PCoA) of bacterial community beta diversity. Two-dimensional PCoA ordination plot based on Bray-Curtis dissimilarity matrices derived from 16S rRNA gene profiling of the peristomial region (PR) bacterial communities in asymptomatic (blue) and symptomatic (red) *Diadema setosum* sea urchins.

#### 3.4.3. Taxonomic Composition and Differentially Represented Taxa

Bacterial microbiome profiling of peristomial swabs revealed marked compositional differences between symptomatic and asymptomatic sea urchins. In symptomatic individuals, the bacterial community was dominated by three key opportunistic marine lineages: Nitrincolaceae reached a mean relative abundance of 38.2% (range: 17.9%–49.8%) in symptomatic individuals compared with only 0.22% in asymptomatic individuals; Similarly, the genera Vibrio and Arcobacter were more abundant in symptomatic than in asymptomatic individuals (18.5% vs. 10.1% and 9.8% vs. 3.7%, respectively). Conversely, asymptomatic sea urchins harbored a distinc different bacterial community characterized by higher relative abundances of Sphingomonadaceae (12.5%), Lactobacillaceae (7.6%), and Pseudomonas (5.5%), whereas each of these taxa accounted for less than 1% of the bacterial community in symptomatic individuals (Figure 5A, Table S2).

**Figure 5.**
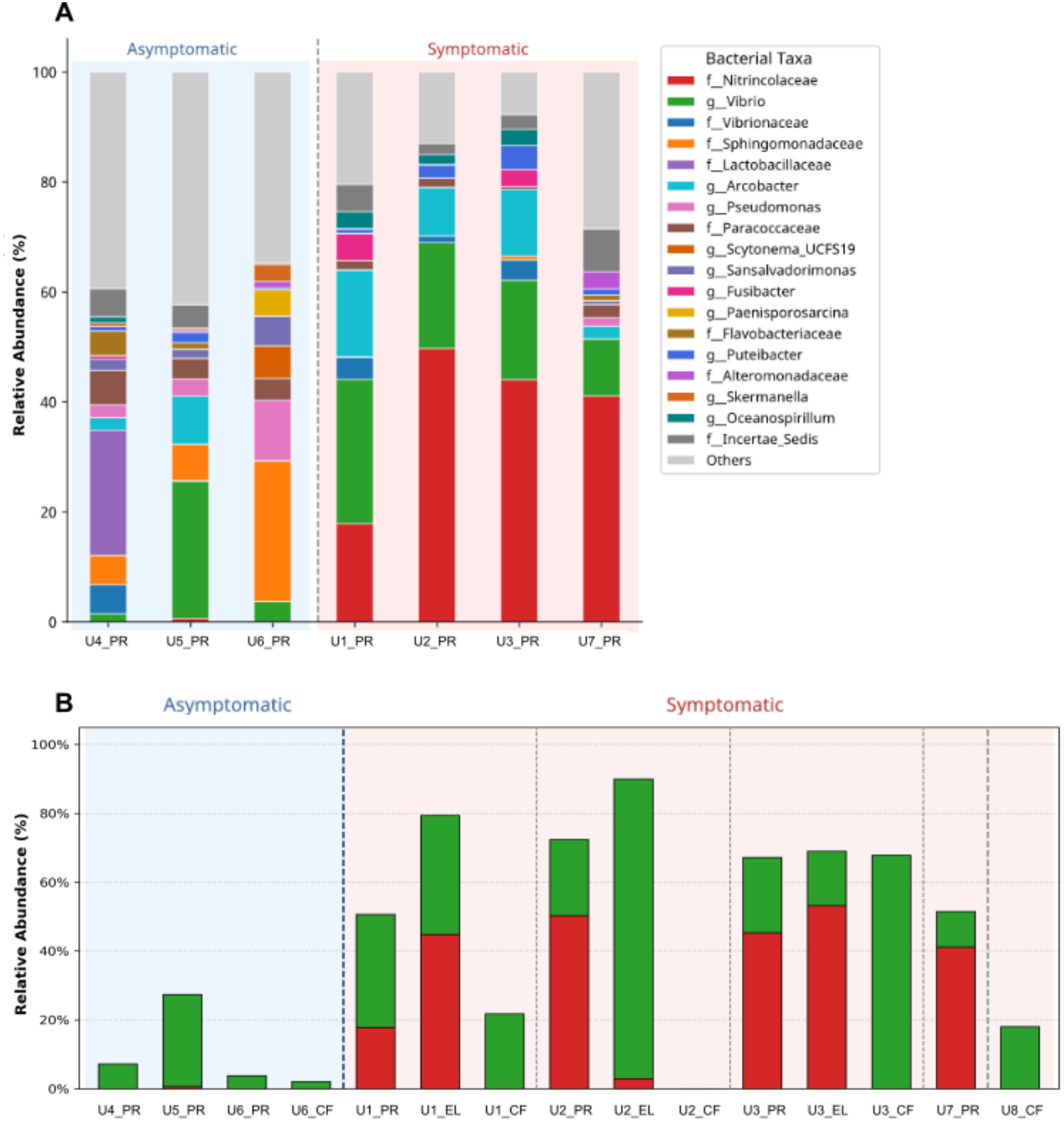
Relative abundance and anatomical distribution of bacterial taxa in asymptomatic and symptomatic sea urchins.

Beyond peristomial swabs, profiling of distinct anatomical body sites (Figure 5B) revealed that the two dominant taxa, Nitrincolaceae and Vibrio, were also highly enriched across other sampled tissues in symptomatic individuals. Specifically, damaged spine/lesion tissues (EL) exhibited massive dominance of Nitrincolaceae and Vibrio (reaching 69%–90% of the total bacterial community), while coelomic fluid samples (CF) showed prominent enrichment of Vibrio (up to 67.9% in sample U3_cf).

Relative taxonomic abundance (%) of bacterial communities derived exclusively from peristomial swabs of asymptomatic and symptomatic *Diadema setosum*. A. Bacterial taxa are annotated at the genus level (prefixed with g_) or at the family level (prefixed with f_) when genus-level assignment was not achieved. “Others” represents taxa with a relative abundance of less than 3%. B. Relative abundance (%) of the bacterial family Nitrincolaceae and the genus Vibrio across the anatomical compartments examined: peristomial region (PR), epidermal lesions (EL), and coelomic fluid (CF).

## 4. Discussion

### 4.1 Detection of *Philaster*-associated scuticociliatosis in the Mediterranean Sea

The present study provides the first molecular and cytological evidence of *Philaster*-associated scuticociliatosis in *Diadema setosum* from the Mediterranean Sea. Symptomatic urchins exhibited disease signs including loss of tube-foot adhesion, spine drooping and paralysis, acute spine shedding, and epidermal tissue loss. Affected individuals died within 24–48 hours after the first signs of disease were observed. These manifestations are consistent with those described in previous reports of scuticociliatosis affecting *Diadema* and other diadematoid sea urchins in the Caribbean (Hewson et al., 2023), the Red Sea (Roth et al., 2024), the Southern Aegean Sea (Demircan et al., 2025), the Gulf of Oman (Ritchie et al., 2024), and the western Indian Ocean (Quod et al., 2025).

Cytological examination of fresh coelomic fluid revealed actively swimming, pyriform ciliated cells consistent with scuticociliate morphology in two of the three symptomatic individuals examined. In contrast, no ciliates were observed in any of the asymptomatic individuals. Complementary molecular evidence was obtained using two independent 18S rRNA gene-based approaches Broad-range eukaryotic amplicon sequencing (NGS) detected sequences assigned to the genus Philaster in all sampled anatomical compartments of symptomatic individuals, but in only one asymptomatic individual (in the coelomic fluid sample). To achieve greater taxonomic specificity, lineage-specific PCR was used to target the previously reported pathogenic Philaster. Specific PCR products were obtained from all symptomatic individuals and sampled almost all anatomical compartments, while only a single faint band was detected, in the external peristomial tissue of one of three asymptomatic individuals. Sanger sequencing of the diagnostic amplicons yielded sequences perfectly matching previously reported sequences of the pathogenic *Philaster apodigitiformis* from the Gulf of Gulf of Eilat and the Southern Aegean Sea. Although diseased *D. setosum* individuals were recorded in the Mediterranean Sea (Zirler et al., 2023; Dinçtürk et al., 2024), and even tested using *Philaster*-specific primers (Roth et al. 2024), no evidence for its presence in diseased urchins was provided so far. Based on these pathological, cytological, and molecular findings, we suggest that the cause of the observed disease is a *Philaster* species, likely of a *Philaster apodigitiformis* strain similar to the one that was found in the Gulf of Eilat in 2024, and from the Southern Aegean Sea in 2025.

### 4.2 Disease-associated shifts in bacterial community composition

In addition to the detection of *Philaster*, bacterial microbiota profiling revealed differences in community structure and taxonomic composition between symptomatic and asymptomatic sea urchins. Alpha-diversity indices showed a consistent trend towards lower diversity in the peristomial region of symptomatic individuals, although these differences were not statistically significant. A similar pattern of reduced alpha diversity in diseased sea urchins has been reported in studies examining disease-associated changes in the surface microbiome of Strongylocentrotus purpuratus (Shaw et al., 2023). The limited sample size in the present study may have reduced statistical power to detect significant differences.

PCoA analysis showed a clear separation between symptomatic and asymptomatic individuals, supported by PERMANOVA and the absence of significant differences in multivariate dispersion. These findings indicate that the observed differences were primarily associated with shifts in bacterial community composition rather than differences in within-group variability. The most pronounced taxonomic difference was the enrichment of Nitrincolaceae in the peristomial region of symptomatic individuals. The genera *Vibrio* and *Arcobacter* also showed higher relative abundances in symptomatic individuals, whereas Sphingomonadaceae and *Pseudomonas* were more abundant in the asymptomatic group. Nitrincolaceae are frequently detected in marine environments and have been associated with phytoplankton and particle-attached bacterial communities. In a study of a North Sea phytoplankton bloom, members of this family were among the dominant bacterial groups associated with larger organic particles (Wang et al., 2024). Their marked enrichment in symptomatic urchins may reflect altered ecological conditions within diseased tissues, potentially favoring bacteria associated with organic matter degradation. However, their functional role in the sea urchin microbiota and their potential contribution to disease progression remain unknown. *Arcobacter* has previously been associated with diseased tissues in the crown-of-thorns sea star (*Acanthaster cf. solaris*), another echinoderm, although its potential role in disease development remained unclear (Høj et al., 2018). The authors suggested that its occurrence could reflect opportunistic proliferation in diseased tissues. This interpretation may also be relevant to the enrichment of Arcobacter observed in symptomatic *D. setosum*. Interestingly, the bacterial taxa associated with DSc-affected urchins in the Caribbean differed from those observed in our Mediterranean *D. setosum*, possibly reflecting differences between the marine environments in which the two studies were conducted (Vilanova-Cuevas et al., 2025).

Among these bacterial groups, *Vibrio* is one of the most extensively studied and frequently reported in association with disease in marine organisms. In marine invertebrates, *Vibrio* species are often described as opportunistic bacteria that may proliferate following primary infection, host impairment or environmental stress. For example, in Pacific oysters (*Crassostrea gigas*), infection with Ostreid herpesvirus 1 (OsHV-1) has been associated with impaired host immune responses and secondary bacterial infections involving opportunistic *Vibrio* species, including *V. splendidus* and *V. aestuarianus* (De Lorgeril et al., 2018). Similarly, thermal stress and *Vibrio* infections in corals have been associated with shifts in the coral microbiome and increased representation of Vibrionaceae, including *V. coralliilyticus* and *V. mediterranei* (Egan & Gardiner, 2016; Martin-Cuadrado et al., 2024). Secondary proliferation of *Vibrio* following viral infections and under environmental stress has also been described in cultured shrimp, where these bacteria often behave as opportunistic pathogens (Newman, 2022).

This observation is consistent with the isolation of Vibrio spp. from diseased *D. setosum* during a mass mortality event in Turkey (Dinçtürk et al., 2024). While the Turkish study identified culturable Vibrio isolates, our findings provide complementary molecular evidence of higher Vibrio representation in the bacterial communities of symptomatic individuals. Taken together, these observations suggest that *Vibrio* may be associated with disease-related changes in *D. setosum*, although its specific role in disease development remains unclear.

Beyond the peristomial tissue, Nitrincolaceae and *Vibrio* were also detected in the additional body compartments examined in symptomatic individuals. Both groups were particularly dominant in the affected tissue, where they together accounted for more than 69% of the relative abundance, whereas only *Vibrio* was detected in the coelomic fluid. Interestingly, the asymptomatic individual in which a faint band was detected in the *Philaster*-specific PCR from the peristomial region also showed a relatively high abundance of *Vibrio*. This raises the possibility that some individuals may carry the scuticociliate without developing disease signs of the disease. However, further investigation using a larger sample size is needed to explore this possibility.

### 4.3. Implications and study limitations

The detection of the *Philaster* lineage in Mediterranean *D. setosum* raises questions about the distribution and ecological significance of scuticociliatosis in the region. As an invasive species, *D. setosum* may not only affect benthic communities through its grazing activity but could also serve as a carrier of pathogens, potentially facilitating their introduction and spread in new environments.

An important unresolved question is whether the pathogenic *Philaster* lineage was co-introduced into the Mediterranean with *D. setosum* or whether the invasive urchin acquired the ciliate after its establishment in the region. The established Lessepsian invasion history of *D. setosum* from the Red Sea via the Suez Canal provides a possible route for its introduction (Bronstein et al., 2016; Zirler et al., 2023). However, the detection of near-identical 18S rRNA gene sequences in the Atlantic/Caribbean and Indo-Pacific/Red Sea regions (Hewson et al., 2023; Roth et al., 2024; Quod et al., 2025) suggests that this lineage may have a much broader geographical distribution. Its presence in the Mediterranean could therefore reflect either co-introduction with the invasive host or introduction through other, independent pathways. The present study cannot distinguish between these possibilities, but resolving the origin and dispersal pathways of this lineage is important for understanding the role of biological invasions in marine pathogen dynamics.

Examples from other marine systems illustrate how introduced species can facilitate the spread of parasites to native hosts. In Europe, the invasive Pacific oyster (*Crassostrea gigas*) has been associated with the introduction of the parasitic copepod *Mytilicola orientalis*, which was subsequently detected not only in the introduced oysters but also in several native bivalve species, providing evidence of parasite spillover (Goedknegt et al., 2017). A similar pattern was reported in the Hawaiian Archipelago, where the introduced bluestripe snapper (*Lutjanus kasmira*) carried the parasitic nematode *Spirocamallanus istiblenni*, which was also detected in native fish species. Genetic evidence indicated that the parasite originated from French Polynesia and was introduced together with its fish host (Gaither et al., 2013). These examples highlight the potential of invasive marine species to act as reservoirs and vectors of infectious agents, facilitating their establishment and subsequent transmission to native hosts.

The potential susceptibility of native Mediterranean Sea urchins to the *Philaster* lineage also warrants investigation, particularly in light of reports of long-term declines in native shallow-water echinoids, including *Paracentrotus lividus* and *Arbacia lixula*, in the eastern Mediterranean (Zirler et al., 2023). Although pathogen transmission to native species and population-level ecological effects were not examined in the present study, the possibility of pathogen spillover highlights the importance of incorporating pathogen surveillance into invasive species monitoring programs. Such surveillance could help identify potential disease threats to native marine communities and inform conservation and management strategies.

In conclusion, this study provides the first molecular and cytological evidence of *Philaster*-associated scuticociliatosis in the *D. setosum* from the Mediterranean Sea, likely of the species *Philaster apodigitiformis*. The study also documents differences in the disease-associated bacterial community composition. These findings highlight the intersection between biological invasions, emerging marine infectious diseases, and host–microbiome interactions. Future studies should include larger-scale surveys and longitudinal monitoring to assess disease prevalence and seasonal patterns, investigate whether environmental factors, particularly seawater temperature, are associated with disease occurrence and progression, and clarify the potential role of the associated bacteria. Experimental infection studies would also help clarify the pathogenic role of the detected lineage and its potential to infect native sea urchins. Together, these investigations will help establish the ecological significance of *Philaster*-associated scuticociliatosis in the Mediterranean and assess its potential implications for native sea urchin populations and marine biodiversity.

