## Supplementary material for "First Molecular and Cytological Evidence of Philaster-Associated Scuticociliatosis and Microbiome shifts in the Invasive Sea Urchin *Diadema setosum* from the Eastern *Mediterranean* Sea": Figure 1

**Figure S1. Diagnostic PCR detection of the *Philaster* lineage in symptomatic and asymptomatic *Diadema setosum*.**

Representative gel image of diagnostic PCR targeting the 18S rRNA gene of Ciliophora to detect the *Philaster* lineage in symptomatic and asymptomatic *D. setosum* individuals. PCR was performed using the degenerate primers 384F and 1147R, yielding an expected amplicon of approximately 750 bp (Dopheide et al., 2008).

(A) Samples from *D. setosum* individuals 1–6 and 8. (B) Samples from individual 7. Individual 8 was analyzed in two replicates, labeled a and b. The DNA size marker (bp) is shown on the left. CF, coelomic fluid; PR, peristomial region; EL, epidermal lesion.

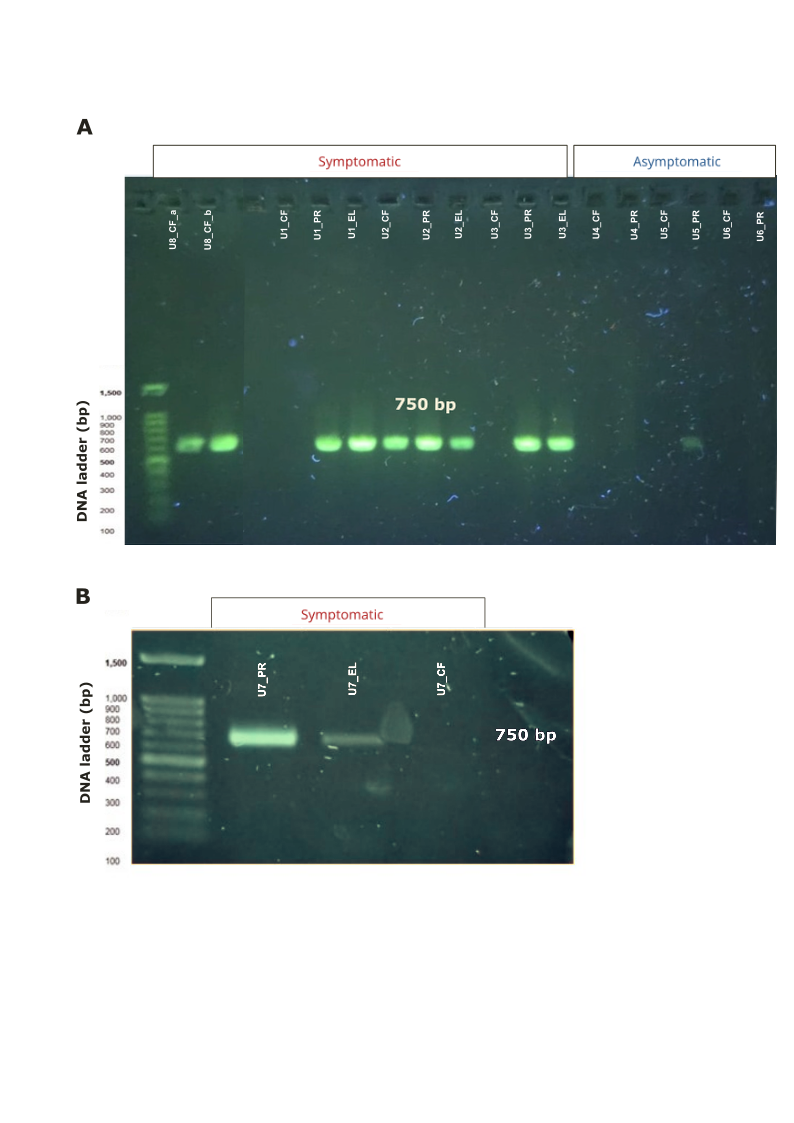
